# Electron Mediators Enhance the Reversal of Methanogenesis for Ethanol Production

**DOI:** 10.64898/2026.12.12.773480

**Authors:** Ruchira Mitra, Hyeon-Ji Hwang, Ingmar H. Riedel-Kruse, Thomas K. Wood

## Abstract

The U.S. biological fuels market consists of 73% ethanol, so it central to the circular carbon economy. We previously reversed methanogenesis to capture both methane and carbon dioxide by cloning methyl-coenzyme M reductase (Mcr) from an unculturable population of anaerobic methanotrophic archaea (ANME-1) into the methanogen *Methanosarcina acetivorans* C2A. Central to this discovery was the observation that only ferric iron was effective as the electron acceptor. Here, we enhance the conversion of methane and carbon dioxide to ethanol via the intermediate acetate by testing various electron mediators to help transfer electrons from the archaeal host to ferric irons. We find that biochar (2 g/L) is superior to both humic acids (0.1 g/L) and the humic acid analog anthraquinone-2,6-disulfonate (AQDS, 2.1 g/L) in terms of the consumption of methane and bicarbonate, and the production of biofilm, ferrous iron, acetate, and ethanol. Therefore, ethanol production from methane using reversed methanogenesis may be improved by facilitating electron export from the methanogen.

## INTRODUCTION

Ethanol is essential for a low-carbon economy [1] and is widely used in transportation [2], pharmaceuticals [3], personal health care/cosmetics [4], food [5], and green chemicals [1]. Since 43% of ethanol production in the United States relies on edible feedstocks such as corn and sugarcane [6], more sustainable sources are necessary [1]. One emerging possible source of ethanol is from the anaerobic conversion of methane and carbon dioxide [7-10].

Beyond its potential use for replacing food crops for ethanol production, utilizing methane that would otherwise escape into the atmosphere is beneficial since methane is a potent greenhouse gas [11]. Most methane emissions are anthropogenic (∼60%, ∼30 Tg/yr), occurring primarily at remote sites from enteric fermentation, livestock manure management, rice cultivation, landfills and wastewater management, biomass burning, oil and gas drilling sites, and coal mining [12]. Hence, capturing methane via microbial oxidation at these remote sites is highly desirable [11]. Since anaerobic methanotrophic archaea (ANME) in marine sediments anaerobically oxidize up to an order of magnitude more methane (∼300 Tg/yr) than methanotrophs [13], which aerobically oxidize methane to methanol [12], anaerobic processes are preferable and more efficient [11]. Furthermore, as the most-abundant greenhouse gas [12], carbon dioxide, is emitted at 42,000 Tg/yr [14] and, unlike aerobic methane oxidation, reversing methanogenesis also captures carbon dioxide (in the form of bicarbonate) along with methane [15].

Despite their advantages, a limitation of utilizing ANME for anaerobic oxidation of methane (AOM) is that they cannot be grown as pure cultures and grow slowly, with lag phases ∼ 60 years and doubling times ∼ seven months [11]. To overcome this limitation, we cloned the genes (*mcrBGA*) for the ANME enzyme that captures methane, methyl-coenzyme M reductase (Mcr) [16], into a genetically-tractable methanogenic host *Methanosarcina acetivorans* [15]. By producing ANME-1 Mcr (Mcr_ANME-1_, using pES1-MAT*mcr3*), we enabled the methanogenic host to capture both greenhouse gases methane and carbon dioxide and to convert them into acetate via reverse methanogenesis, allowing for the first time anaerobic growth on methane by a pure culture [15]. This breakthrough was predicated on the discovery that ferric iron could be used as the terminal electron acceptor [15]. Methane-dependent growth through recombinant expression of active Mcr_ANME-1_ was proven by a 5-fold increase in cell number over 6 weeks of incubation [15] and by isotope-tracing experiments in which carbon from both methane (^13^CH_4_) and bicarbonate (^13^C bicarbonate) were incorporated into acetate by Mcr_ANME-1_ [15]; bicarbonate utilization was shown again recently with this strain producing protein engineered Mcr_ANME-1_ [8].

Surprisingly, the host *M. acetivorans* Mcr that primarily generates methane, Mcr_*M*.*a*.,_ underwent appreciable reverse methanogenesis (∼40% of the heterologously expressed Mcr_ANME-1_ based on cell counts and methane consumption) [15], indicating for the first time that *M. acetivorans* can perform reverse methanogenesis using its native Mcr_*M*.*a*._, although at substantially lower rates than with the Mcr_ANME-1_ [15]. All previous reports have only documented trace reverse methanogenesis [17]. Using ferric iron as the electron acceptor to achieve this reversed methanogenesis, additional insights into the biochemistry for this growth on methane by *M. acetivorans* using Mcr_*M*.*a*.._ were subsequently corroborated [18], and growth on methane by reversing methanogenesis with ferric iron as the electron acceptor and the formation of acetate by *M. acetivorans* using Mcr_*M*.*a*.._ has been corroborated [19].

Using Mcr_ANME-1_ to reverse methanogenesis in *M. acetivorans*, we were able to convert methane into (i) the biodegradable plastic building block *L*-lactate by adding 3-hydroxybutyryl-CoA dehydrogenase (Hbd) from *Clostridium acetobutylicum* [20], (ii) electricity by utilizing a synthetic consortium to create the first microbial fuel cell that captures methane [21,22] as well as produces electricity as well as any biofuel cell [22], (iii) acetate [15], and (iv) ethanol by utilizing its native *M. acetivorans* enzymes, most likely its aldehyde ferredoxin oxidoreductase (AOR) and alcohol dehydrogenase (Adh) with ferric iron as the electron acceptor [7-10]:

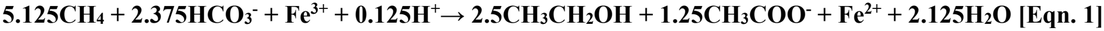

This production of ethanol from growth on methane using ferric iron as the electron acceptor by reversing methanogenesis with *M. acetivorans* was recently corroborated [23]. Moreover, we increased ethanol production via the reversal of methanogenesis by *M. acetivorans* with cloned Mcr_ANME-1_ by silencing the chromosomal Mcr_*M*.*a*._ that primarily produces methane via RNAi [7] as well as by performing the first directed evolution of any Mcr, that of Mcr_ANME-1_ [8]. Hence, *M. acetivorans* producing Mcr is a proven, robust chassis for green chemistry that captures both methane and carbon dioxide.

Recently, methanogenesis was reversed with *M. acetivorans* to synthesize polyhydroxybutyrate by using biochar as the terminal electron acceptor [24], although ferric iron was a better electron acceptor. Moreover, ANME evolved from methanogens by both creating Mcr that captures rather than produces methane and by adding electron transport machinery such as multiple heme complexes [25], and mediators have been suggested to be important for increasing the reversal of methanogenesis [23]. Therefore, given the importance of electron transfer in reversing methanogenesis and the superiority of ferric irons as the terminal electron acceptor (**Eqn. 1**), we investigated whether the addition of electron mediators to transfer electrons from the methanogenic host to ferric iron would enhance ethanol production.

## METHODS

### Archaeal strain and culture conditions

*M. acetivorans* C2A with plasmid pES1-MAT*mcr3* (Amp^R^, Pur^R^, R6K *ori*, C2A *ori*, P_mcr_ANME-1_::*mcrBGA*_ANME-1_), henceforth “C2A/pES1-MAT*mcr3*” [15] was routinely grown anaerobically at 39 ^°^C in high salt (HS) medium buffered with 50 mM 1,4-piperazinediethanesulfonic acid (PIPES) [15] and 48 mM sodium bicarbonate supplemented with 2.5 g/L yeast extract (HSYE) with methanol (0.5% v/v) as the carbon source and Na_2_S·9H_2_O (0.025% w/v) as the reducing agent. Puromycin (2 µg/mL) was used to maintain plasmid pES1-MAT*mcr3* in C2A [15]. The pH of the medium was 6.5. HSYE medium (100 mL) was inoculated with a thawed 1.8 mL aliquot of each glycerol stock in an anaerobic chamber, the bottles were sealed, and cultures were incubated at 200 rpm for 7 to 10 days to a turbidity at 600 nm of ∼ 0.5.

For the conversion of methane to ethanol, methanol-grown cells were concentrated to a turbidity of ∼20 by centrifugation at 5,000 rpm for 20 min. The cell pellet was washed three times to remove residual methanol with HS medium containing 48 mM sodium bicarbonate, 0.025% w/v Na_2_S·9H_2_O. Washed cell pellets were then resuspended in 12 mL of HS medium containing 48 mM sodium bicarbonate, and 0.025% w/v Na_2_S·9H_2_O in 40 mL glass vials; freshly prepared and filter-sterilized (0.22 μm) FeCl_3_ (10 mM) was added to the culture as the electron acceptor. Hence, the only carbon and energy source was methane. The vials were crimpled sealed, and the liquid phase was then sparged with 99% of methane at 70 mL/min for 5 min using both inlet and outlet needles to allow continuous gas exchange and prevent pressure buildup. The headspace (28 mL) was fully replaced with methane, and the pressure was maintained at atmospheric pressure. The crimp-sealed vials were then incubated inverted at 250 rpm to prevent gas loss.

### Electron mediators

For the conversion of methane into ethanol, humic acids were added at 0.1 g/L to facilitate electron transfer [21,22]. As biochar at 0.22 g/L is an effective electron acceptor for AOM [24], its effect on methane conversion to ethanol was tested at concentrations 0.22 g/L, 1 g/L, and 2 g/L. The humic acids analog anthraquinone-2,6-disulfonate (AQDS) at 2.1 g/L acts as an electron shuttle during AOM [18], and hence its effect was also evaluated.

### Total protein estimation

Total protein was quantified using the Bradford assay (Bio-Rad Laboratories, Hercules, CA, USA) as described previously using calibration curves based on the culture medium [7-10]. For biofilm protein estimation, biofilms were resuspended in 1 mL distilled water, vortexed for 30 s and heated at 90°C for 60 min to lyse cells. 10 µL of lysate in 96-well plate was mixed with 200 µL of Quick Start Bradford 1× Dye Reagent (Bio-Rad). After 30 s of shaking, the absorbance was measured at 595 nm. Protein concentrations were determined using bovine serum albumin (BSA) calibration curves prepared in the corresponding culture condition to account for potential interference from medium components, including 10 mM FeCl_3_ and biochar where applicable.

### Gas chromatography

Methane, ethanol, and acetate were analyzed by gas chromatography using an Agilent 6890N gas chromatograph with nitrogen as the carrier gas as described previously [7-10]. Concentrations were calculated from a respective calibration curve prepared using standard concentrations in the same medium composition as used in the experiments.

### Ferrous iron and bicarbonate assays

Ferrous iron production was analyzed by the ferrozine assay to evaluate ferric iron reduction as described previously [7]; the ferrous iron concentration was calculated from calibration curves prepared using FeSO_4_·7H_2_O solutions in the same medium containing 10 mM FeCl_3_ and biochar, where applicable. Bicarbonate concentrations in the cultures were determined using the carbon dioxide enzymatic assay (Type KY1; Diazyme Laboratories, Inc., Poway, CA, USA), as described previously [8]. The bicarbonate calibration curve was prepared using the same medium composition containing 10 mM FeCl_3_ and biochar, where applicable.

### Statistical analysis

Statistical analysis was performed using GraphPad Prism 10. Data are represented as the mean ± standard deviation (SD) of at least three independent cultures. Student’s T-test was performed to evaluate the difference between data sets, with probability values (p) < 0.05 considered significant.

## RESULTS

### Rationale

Previously, we showed that methanogenesis in C2A/pES1-MAT*mcr3* could be reversed to convert methane and carbon dioxide into acetate by producing Mcr_ANME-1_ [15] and transferring electrons to ferric iron. Then we found the acetate may be further transformed to ethanol, probably via its native aldehyde ferredoxin oxidoreductase and alcohol dehydrogenase [9,10]. We thus hypothesized here that we could enhance ethanol production from methane by adding electron mediators to the growth medium to facilitate electron export from the cell to ferric iron. To amplify the anaerobic microbial transformations, we used high-density cell cultures (OD ∼20) with methane as the only carbon and energy source supplemented with 10 mM ferric iron as the terminal electron acceptor (**Eqn. 1**) and measured methane and bicarbonate consumption, along with intermediate acetate, ferrous iron, biofilm, and ethanol production.

### Biochar increases methane and bicarbonate conversion to ethanol, biofilm, and ferrous iron

To test our hypothesis, we added electron mediators and investigated whether they facilitated enhanced electron export to the terminal electron acceptor ferric iron and resulted in increased ethanol production during reversed methanogenesis. Hence, we added humic acids (0.1 g/L), biochar (from 0.22 to 2 g/L), and AQDS (2.1 g/L) and found biochar at 2 g/L was superior to the other electron mediators humic acids and AQDS and resulted in 4 ± 2-fold more methane consumption compared to ferric iron alone (**Fig. 1A**).

**Fig. 1.**
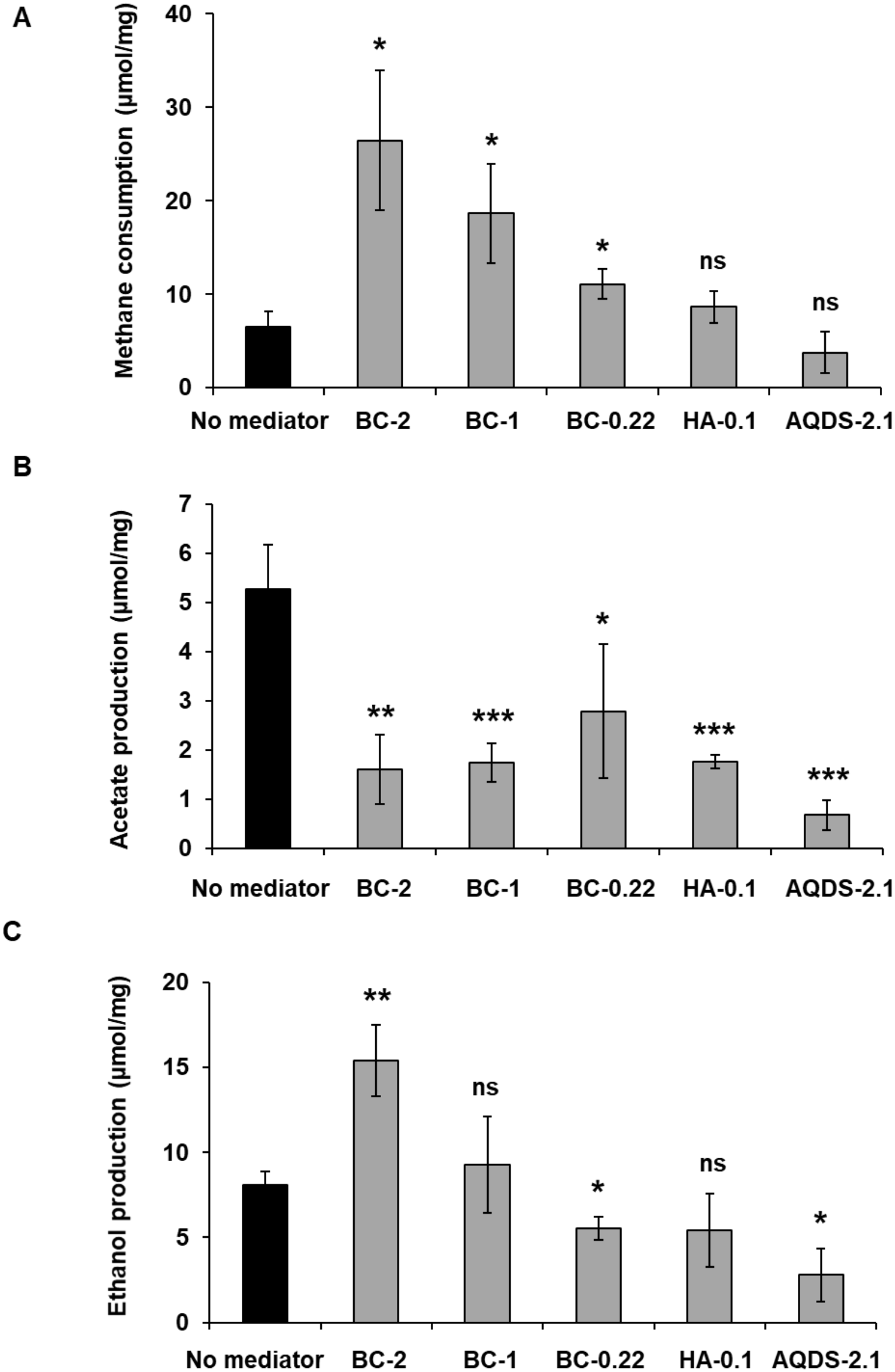
Electron mediator biochar increases ethanol production from methane by *M. acetivorans* C2A/pES1-MAT*mcr3*. **(A)** Normalized methane consumed by *M. acetivorans* C2A/pES1-MAT*mcr3*, **(B)** normalized intermediate acetate produced, and (**C**) normalized ethanol produced. Values are normalized by initial total protein (OD ∼ 20) with methane as the only carbon and energy source; all cultures contained 10 mM ferric iron. Cultures were incubated for six days. BC-2 indicates HS media containing biochar (2 g/L), BC-1 indicates HS media containing biochar (1 g/L), BC-0.22 indicates HS media containing biochar (0.22 g/L), HA-0.1 indicates HS media containing humic acids (0.1 g/L), AQDS-2.1 indicates HS media containing AQDS (2.1 g/L). Statistical significance was determined by comparing electron mediators to the “no mediator” control. Bars and error bars are the mean and standard deviation of at least three independent cultures. * p < 0.05, ** p ≤ 0.005, *** p ≤ 0.0005; ns, non-significant.

Corroborating the methane consumption results, we found the normalized acetate values (**Fig. 1B**) were low with biochar at 2 g/L since the intermediate acetate was converted into ethanol (**Fig. 1C**), and the highest ethanol concentrations were found with addition of 2 g/L biochar, which was 1.9 ± 0.3-fold higher compared to ferric iron alone. Consistently, greater biofilm levels were seen with biochar (**Fig. 2**) since methane is converted by C2A/pES1-MAT*mcr3* in biofilms [15]. With 2 g/L biochar, the biofilm protein was 4 ± 2 -fold higher (**Fig. 3A**) and ferrous iron production was 3 ± 2-fold higher (**Fig. 3B**) compared to ferric iron alone, supporting that biochar facilitated electron transfer to ferric iron while forming more biofilm at the methane-medium interface (**Fig. 2**). Consistently, bicarbonate consumption was 2.6 ± 0.7 -fold higher with 2 g/L biochar than ferric iron alone (**Fig. 3C**).

**Fig. 2.**
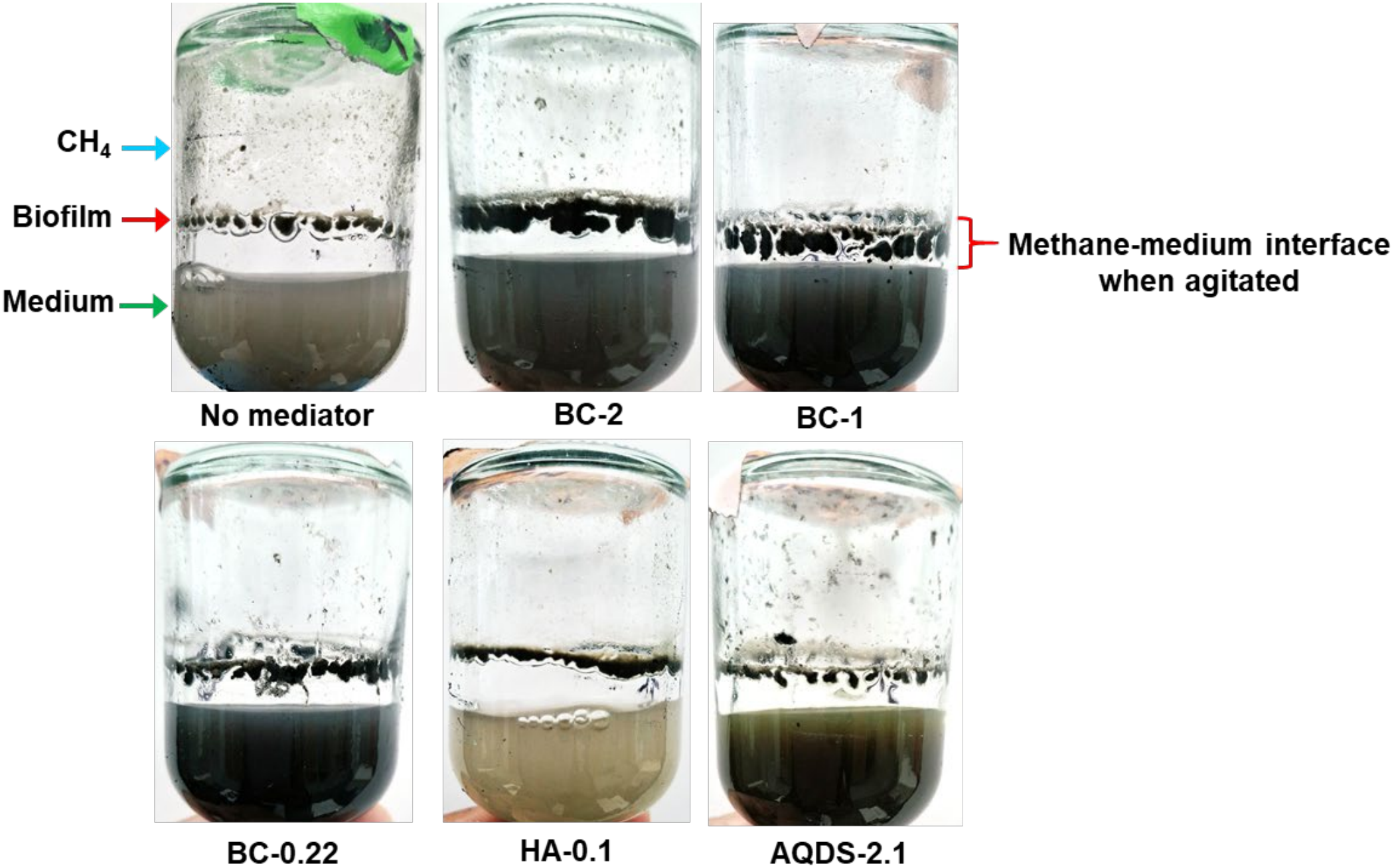
Biofilm formation during methane cultivation in inverted vials by *M. acetivorans* C2A/pES1-MAT*mcr3*. Biofilms at the methane-medium interface in inverted vials (indicated by a red arrow) after six days of incubation in HS medium with methane as the only carbon source. All cultures contained 10 mM ferric iron. The blue arrow indicates methane in headspace of the vial, the red arrow indicates biofilm formation at the methane-medium interface during incubation with an agitation speed of 200 rpm (indicated by a red bracket), and the green arrow indicates HS-medium. Representative images shown from three independent cultures during static condition.

**Fig. 3.**
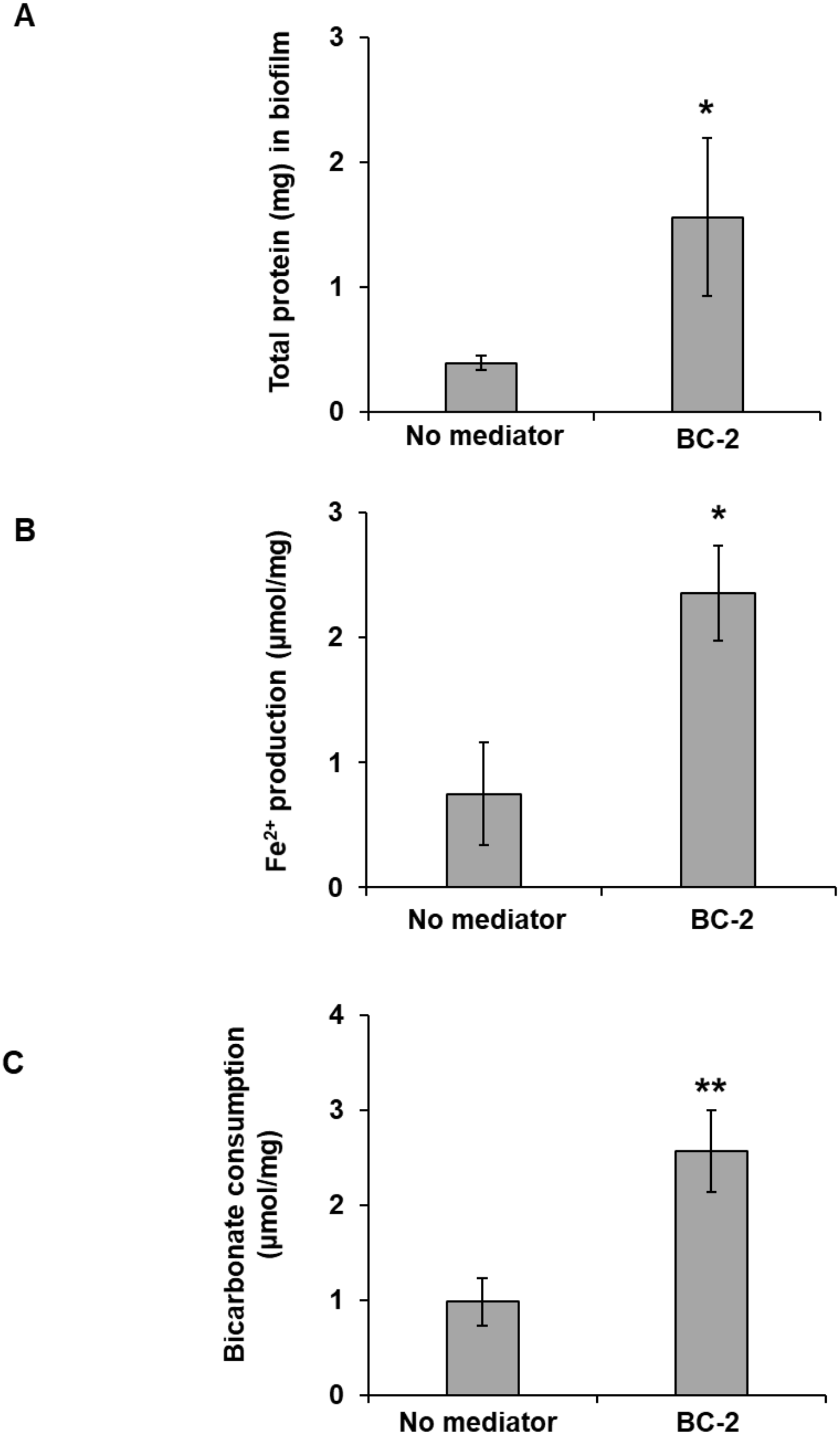
Biochar increases biofilm protein and bicarbonate consumption by *M. acetivorans* C2A/pES1-MAT*mcr3*. **(A)** Total protein in biofilm produced, **(B)** normalized ferrous iron produced, and **(C)** normalized bicarbonate consumed. Values are normalized by initial total protein (OD ∼ 20). All cultures contained 10 mM ferric iron. Cultures were incubated for six days. BC-2 indicates HS media containing biochar (2 g/L). Statistical significance was determined by comparing BC-2 to the “no mediator” control. Bars and error bars are the mean and standard deviation of at least three independent cultures. * p < 0.05, ** p ≤ 0.005.

Based on the data from **Fig. 1** and **Fig. 3C**, the carbon and electron recoveries with 2 g/L biochar were 110 ± 30% and 90 ± 30%, respectively (**Table 1**). Hence, the stoichiometry of **Eqn. 1** was verified.

**Table 1.**
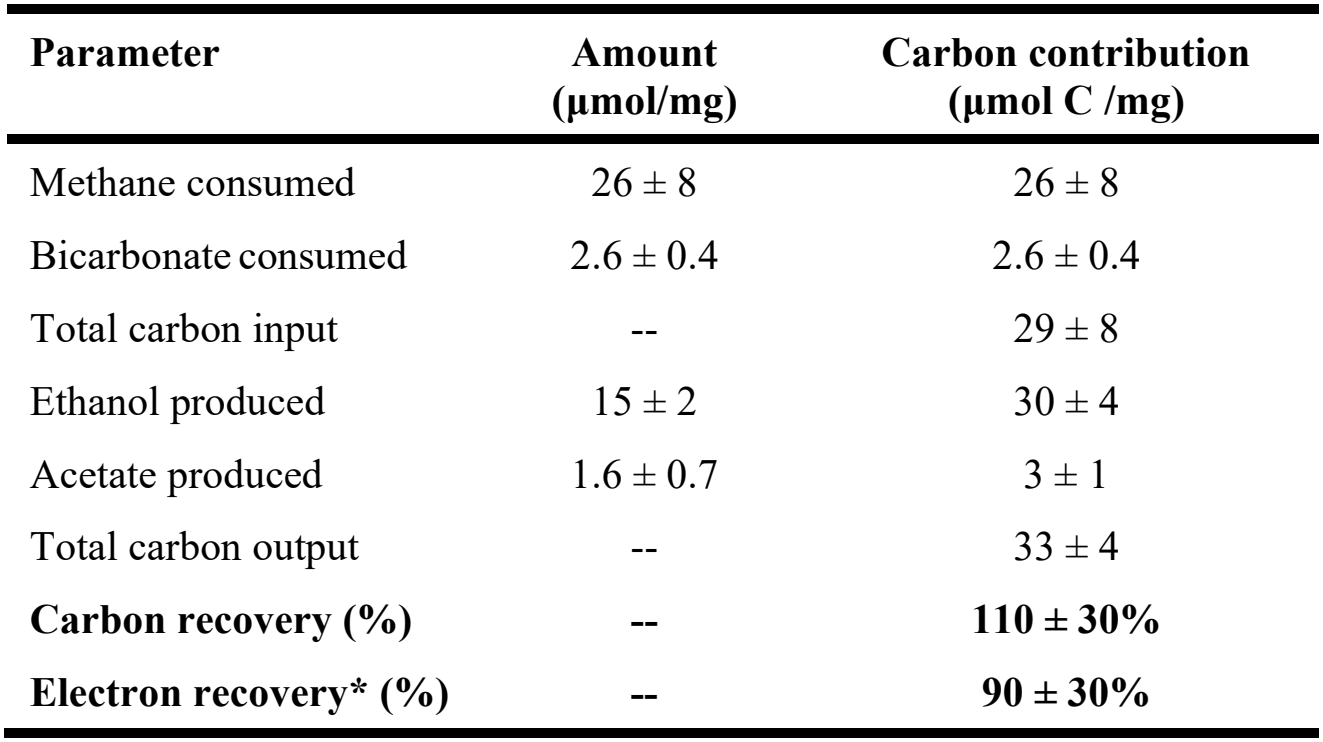
Carbon and electron balances with biochar (2 g/L). Methane consumption, ethanol and acetate production data are from **Fig. 1**, and bicarbonate consumption data is from **Fig. 3C**.

## DISCUSSION

Our results demonstrate clearly that ethanol production using ferric iron (10 mM) as the final electron acceptor may be increased by the addition of electron mediators, with the greatest increase from the addition of 2 g/L biochar (**Fig. 1**). These results align well with our previous results demonstrating electron mediators increase the production of electricity in a biofuel cell, in which adding the mediator humic acids facilitated the transfer of electrons to the anode from the conversion of methane to acetate (eight electrons per four moles of methane consumed by *M. acetivorans* producing Mcr_ANME-1_) and the electrons from acetate conversion to bicarbonate (an additional eight electrons per mole by *Geobacter sulfurreducens*) [22]. Similarly, the addition of riboflavin and AQDS enhance electron transfer from *Desulfovibrio* spp. to ferric iron [26].

Biochar at 2 g/L enhanced biofilm formation at the methane-medium interface (**Fig. 2**), indicating that more surface-associated growth increases methane and bicarbonate uptake and its conversion to ethanol. Hence, this work provides an effective strategy of pairing Mcr_ANME-1_ expressing *M. acetivorans* with ferric iron and biochar to enhance methane conversion to ethanol.

## CREDIT AUTHORSHIP CONTRIBUTION STATEMENT

**Ruchira Mitra:** Investigation, Methodology, Data curation, Writing - original draft, Writing - review & editing. **Hyeon-Ji Hwang:** Data curation. **Ingmar H. Riedel-Kruse:** Fund acquisition, Writing – review & editing. **Thomas K. Wood:** Supervision, Conceptualization, Project administration, Fund acquisition, Writing - original draft, Writing - review & editing.

## DECLARATION OF COMPETING INTERESTS

The authors declare no competing interests.

## ACKNOWLEDGEMENTS

We thank J. Cuello, R. Sierra Alvarez, and members of the Riedel-Kruse Lab for stimulating discussions.

## FUNDING STATEMENT

This work was supported by funds provided by the NSF-FMRG grant 2229070.

## DATA AVAILABILITY

All data are contained within the manuscript.

## Notes

### Competing Interest Statement

The authors have declared no competing interest.

## REFERENCES

[1] T. Vacharanukrauh, A. Soottitantawat, N. Thongchul, W. Kiatkittipong, N. Weeranoppanant, S. Assabumrungrat, A review on comprehensive strategies for decarbonizing bioethanol production process, Green Energy Resour 3 (2025) 100153. 10.1016/j.gerr.2025.100153.

[2] M. Balat, H. Balat, Recent trends in global production and utilization of bio-ethanol fuel, Appl Energy 86 (2009) 2273–2282. 10.1016/j.apenergy.2009.03.015.

[3] N. Fine-Shamir, A. Dahan, Ethanol-based solubility-enabling oral drug formulation development: Accounting for the solubility-permeability interplay, Int J Pharm 653 (2024) 123893. 10.1016/j.ijpharm.2024.123893.

[4] M. Celikoglu, C. Raab, H. Vollert, J. Harder, X. Liu, J.F. Baines, J.W. Fluhr, C.M. Keck, et al., A pilot study on the cutaneous effects of ethanol in a moisturizing cream on non-lesional skin of patients with atopic dermatitis, Sci Rep 15 (2025) 32536. 10.1038/s41598-025-18487-9.

[5] Y. Herdiana, Alcohol in Daily Products: Health Risks, Cultural Considerations, and Economic Impacts, Risk Manag Healthc Policy 18 (2025) 217–237. 10.2147/rmhp.S495493.

[6] S. Ramsey, B. Williams, P. Jarrell, T. Hubbs, Global demand for fuel ethanol through 2030, Economic Research Service US Department for Agriculture. https://www.ers.usda.gov/webdocs/outlooks/105762/bio-05.pdf 5239 (2023).

[7] H.-J. Hwang, R. Mitra, R. García-Contreras, I. Gurgan, V. Angarita-Zapata, M. Parasa, V. Sanchez-Torres, I.H. Riedel-Kruse, et al., Enhancing reverse methanogenesis using antisense RNA-mediated silencing, Chem Eng J 549 (2026) 182219. 10.1016/j.cej.2026.182219.

[8] H.-J. Hwang, M. Parasa, R. Mitra, R. García-Contreras, V. Angarita-Zapata, I.H. Riedel-Kruse, T.K. Wood, Engineering methyl-coenzyme M reductase for enhanced methane and carbon dioxide capture through biofilm growth, Trends Biotechnol (2026). 10.1016/j.tibtech.2026.11.002.

[9] R. Mitra, Y. Choi, H.-J. Hwang, R. García-Contreras, V. Angarita-Zapata, S. Toya, I. Gurgan, I.H. Riedel-Kruse, et al., Reversing methanogenesis to produce ethanol, Commun Earth Environ 7 (2026) 599. 10.1038/s43247-026-03601-0.

[10] R. Mitra, H.-J. Hwang, Y. Choi, I. Riedel-Kruse, T.K. Wood, Methanogenic Ethanol Production from Acetate, bioRxiv (2026) 2026.2007.2007.736952. 10.64898/2026.07.07.736952.

[11] T.K. Wood, I. Gurgan, E.T. Howley, I.H. Riedel-Kruse, Converting methane into electricity and higher-value chemicals at scale via anaerobic microbial fuel cells, Renew Sustain Energy Rev 188 (2023) 113749. 10.1016/j.rser.2023.113749.

[12] F.J. Tucci, A.C. Rosenzweig, Direct methane oxidation by copper-and iron-dependent methane monooxygenases, Chem Rev 124 (2024) 1288–1320. 10.1021/acs.chemrev.3c00727.

[13] K. Knittel, A. Boetius, Anaerobic oxidation of methane: progress with an unknown process, Annu Rev Microbiol 63 (2009) 311–334. 10.1146/annurev.micro.61.080706.093130.

[14] P. Friedlingstein, M. O′Sullivan, M.W. Jones, R.M. Andrew, D.C.E. Bakker, J. Hauck, P. Landschützer, C. Le Quéré, et al., Global Carbon Budget 2025, Earth Syst Sci Data Discuss 2025 (2025) 1–139. 10.5194/essd-2025-659.

[15] V.W.C. Soo, M.J. McAnulty, A. Tripathi, F. Zhu, L. Zhang, E. Hatzakis, P.B. Smith, S. Agrawal, et al., Reversing methanogenesis to capture methane for liquid biofuel precursors, Microb Cell Fact 15 (2016) 11. 10.1186/s12934-015-0397-z.

[16] S. Shima, M. Krueger, T. Weinert, U. Demmer, J. Kahnt, R.K. Thauer, U. Ermler, Structure of a methyl-coenzyme M reductase from Black Sea mats that oxidize methane anaerobically, Nature 481 (2012) 98–101. 10.1038/nature10663.

[17] J.J. Moran, C.H. House, K.H. Freeman, J.G. Ferry, Trace methane oxidation studied in several Euryarchaeota under diverse conditions, Archaea 1 (2005) 303–309. 10.1155/2005/650670.

[18] Z. Yan, P. Joshi, C.A. Gorski, J.G. Ferry, A biochemical framework for anaerobic oxidation of methane driven by Fe(III)-dependent respiration, Nat Commun 9 (2018) 1642. 10.1038/s41467-018-04097-9.

[19] Z. Yan, K. Du, Y. Yan, R. Huang, F. Zhu, X. Yuan, S. Wang, J.G. Ferry, Respiration-driven methanotrophic growth of diverse marine methanogens, Proc Natl Acad Sci U S A 120 (2023) e2303179120. 10.1073/pnas.2303179120.

[20] M.J. McAnulty, V.G. Poosarla, J. Li, V.W. Soo, F. Zhu, T.K. Wood, Metabolic engineering of Methanosarcina acetivorans for lactate production from methane, Biotechnol Bioeng 114 (2017) 852–861. 10.1002/bit.26208.

[21] M.J. McAnulty, V. G. Poosarla, K.-Y. Kim, R. Jasso-Chávez, B.E. Logan, T.K. Wood, Electricity from methane by reversing methanogenesis, Nat Commun 8 (2017) 15419. 10.1038/ncomms15419.

[22] R. Yamasaki, T. Maeda, T.K. Wood, Electron carriers increase electricity production in methane microbial fuel cells that reverse methanogenesis, Biotechnol Biofuels 11 (2018) 211. 10.1186/s13068-018-1208-7.

[23] Y. Yan, X. Huang, K. Du, S. Li, Y. Liang, S. Wang, X. Yuan, J.G. Ferry, et al., Reversing methanogenic archaea to mitigate anthropogenic methane emissions and generate value-added products, Trends Biotechnol (2026). 10.1016/j.tibtech.2026.04.019.

[24] S.-z. Li, Y.-f. Yan, Z.-f. Kang, X.-z. Yuan, S.-g. Wang, Z. Yan, Synergistic Integration of Engineered Methanogenic Archaea and Biochar for Methane Upcycling to Biodegradable Plastics: A Circular Economy Approach, Environ Sci Technol 59 (2025) 23362–23373. 10.1021/acs.est.5c06115.

[25] P.H. Woods, D.R. Speth, R. Laso-Pérez, D.R. Utter, S.E. Ruff, V.J. Orphan, Identification of key steps in the evolution of anaerobic methanotrophy in Candidatus Methanovorans (ANME-3) archaea, Sci Adv 11 (2025) eadq5232. 10.1126/sciadv.adq5232.

[26] Q. Cheng, D.E. Holmes, D. Xu, D.R. Lovley, Fe(III) oxide respiration by a Desulfovibrio species lacking canonical outer-membrane electron transfer systems, mBio 17 (2026) e02206–02226. 10.1128/mbio.02206-26.

